# High-resolution Carbon Uptake Profiling Reveals Growth-decoupled Sucrose Production in the Cyanobacterium *Synechococcus elongatus* UTEX 2973

**DOI:** 10.64898/2026.12.17.774910

**Authors:** Christopher M. Jones, Himadri B. Pakrasi

## Abstract

Quantifying CO_2_ uptake rates is crucial for gauging the bioproduction capabilities of algae and cyanobacteria, however, it has been difficult to determine this key parameter *in situ*. The Automated Carbon and CO_2_ Experimental Sampling System (ACCESS) is a first-of-its-kind, low cost autosampling device-method that provides *in situ* high resolution volumetric CO_2_ uptake rates and the total amount of fixed carbon from any phototrophically grown culture. Here we present second generation improvements to ACCESS (ACCESS v2) that decrease the noise, increase the sensitivity, increase the sampling resolution, and gives high temporal resolution specific CO_2_ uptake rates as well as an estimation of total biomass-associated and secreted carbon. Additionally, to demonstrate the utility of ACCESS we examined CO_2_ uptake in *Synechococcus elongatus* UTEX 2973 across different light and CO_2_ regimes to illuminate optimal bioproduction conditions. Using these conditions we analyzed sucrose production in 2973_cscB^+^ and reveal a growth-decoupled sucrose production phenotype where up to 80% of fixed carbon is secreted as sucrose while the cells remain in a growth-arrested but metabolically active state for 8 days producing sucrose at a constant rate of 0.71 g/L/day that reaches a final titer of approximately 6 g/L. ACCESS v2 reveals that maximum CO_2_ fixation is significantly underutilized during growth-arrested sucrose production in UTEX 2973 indicating that further engineering is required to maximize sucrose production in this strain.

## Introduction

Global CO_2_ emissions continue to exceed 30 billion tons per year [1] and record setting temperature increases continue year after year [2]. General consensus holds that an erratic future climate as a result of the inexorable warming will negatively impact agriculture [3], health [4], and result in significant economic losses of, for example, ca. 1.2% of United States gross domestic product for every 1°C of warming above pre-industrial levels [5]. Alternative technologies in key sectors of the economy that do not rely on fossil carbon, i.e. energy, materials, and transportation, are therefore still sorely needed.

Cyanobacteria and algae offer potential technologies that could possibly supply a non-fossil carbon contribution to global fuel and chemical demand because they display 50-100% increases in areal productivities compared to terrestrial plants [6–8] yet do not require arable land nor fresh water to grow [9]. Cyanobacteria are particularly attractive because most species are simple gram-negative bacteria that are naturally transformable [10, 11] with many displaying 2-3 hour maximum doubling times [12–14] and also possess compatibility with common genetic tools used to engineer heterotrophic bacteria, including inducible heterologous promoters [15–17], site-specific recombinases [18], transposon mutagenesis systems [19], CRISPR systems [20, 21], and orthogonal monomeric RNA polymerases [22]. Thus, cyanobacteria-based synthetic biology has blossomed over the past two decades giving rise to a multitude of reports detailing the production of a diverse array of commodity and specialty chemicals, fuels, and biologics directly from light and CO_2_ [23–25].

However, cyanobacterial product titers are consistently lower than likewise-engineered heterotrophic systems, often by at least an order of magnitude [26–29], which prevents any cyanobacterial-based cell factory technologies from entering into competitive markets. Therefore, contriving ways to increase these titers, if possible, is necessary. One crucial aspect towards understanding and improving these low levels of production is the realization of a simple method to quantify CO_2_ uptake in cyanobacterial batch culture, analogous to the routine quantification of sugar uptake in heterotrophic production systems. Without such a method, many key production parameters like the maximum and instantaneous rates of carbon consumption, the duration of carbon consumption, and the carbon-yield remain largely unknown in the vast majority of cyanobacterial production reports rendering it difficult to gauge the performance of engineered cyanobacterial strains.

As a solution to this problem, the Automated Carbon and CO_2_ Experimental Sampling System (ACCESS) was developed [30]. ACCESS is a first-of-its kind, low cost autosampling system that provides *in situ* high-temporal resolution volumetric CO_2_ uptake rates of any phototrophically grown culture, and revealed, for the first time, the dynamic volumetric CO_2_ uptake profiles over the entire growth phase of two commonly used cyanobacterial strains, *Synechococcus sp.* PCC 7002 and *Synechocystis sp.* PCC 6803 across different light and CO_2_ regimes [30]. However, this first-generation build (ACCESS v1) was limited by high variance and a reliance on low-temporal resolution growth curves which prevented the determination of specific CO_2_ uptake rates. Here we present a second generation ACCESS (ACCESS v2) that collectively addresses these shortcomings. To demonstrate the instruments utility, we then applied ACCESS v2 to *Synechococcus elongatus* UTEX 2973 across different light and CO_2_ regimes to determine the optimal conditions for bioproduction. Applying this information to 2973_cscB^+^, a strain engineered to secrete sucrose, we demonstrate that a non-light-limited growth-arrested sucrose producing state is possible in this organism that continuously secretes sucrose at a rate of approximately 0.7 g/L/day for 8 days at an average carbon-yield of up to 80%. Additionally, ACCESS revealed that the CO_2_ fixing capacities in the growth-arrested state are dynamic and potentially underutilized in 2973_cscB^+^ by as much as a factor of 2 indicating that further metabolic engineering and/or genetic modifications are required to maximize sucrose production in this strain. Taken together, this report demonstrates how an instrument like ACCESS can assist phototrophic bioproduction projects and complement engineering strategies.

### ACCESS v2

The Automated Carbon and CO_2_ Experimental Sampling System (ACCESS) automatically samples the CO_2_ levels and flow rates in the off-gas of a series of bubble-tube cultures, media blanks, and an empty reference tube using an Arduino regulated mini-solenoid array coupled to an IR gas analyzer and flow sensor (**Figure 1A**) [30]. Through sequential and discontinuous in-line monitoring of these samples, referred to herein as a “loop-based” sampling method, the difference in the CO_2_ mass transfer rates between gas entering and exiting a statistically representative series of cultures and media blanks is recorded automatically once on average every 38 minutes which allows the user to construct a high resolution volumetric CO_2_ uptake rate profile (**Figure 1B, Supplemental Figure 1,2,** see Supplement for a more detailed explanation). While the original ACCESS instrument (ACCESS v1) established that this loop-based sampling method provides accurate volumetric CO_2_ uptake rates and total fixed carbon levels, the device was hindered by noisy data sets and low resolution turbidity measurements which reduced the precision of the rate metrics and prevented the determination of high resolution specific CO_2_ uptake rates, respectively [30]. ACCESS v2 was constructed to address these issues primarily by employing the use of a Multicultivator (Photon Systems Instruments, Czech Republic) which gives more precise flow rate control as well as high resolution turbidity measurements (**Figure 1A**). The tighter flow rate control in ACCESS v2 decreased the noise of the instrument compared to ACCESS v1 by a factor of 2 and increased the sensitivity by a factor of 3, with a limit of detection decreasing from 435 mg CO_2_/L_culture_/day to 142 mg CO_2_/L_culture_/day (**Supplemental Figure 4,5**). The high resolution turbidity measurements generated by the multicultivator, once corrected using an equation provided by the manufacturer, is shown here to accurately correlate with traditional 1-cm pathlength turbidity measurements and colony forming unit determinations (**Supplemental Figure 6**), and now allows ACCESS v2 to provide accurate high resolution specific CO_2_ uptake rates as well as an estimation of biomass-associated and secreted total carbon levels. Lastly, ACCESS v2 employs 4 culture tubes and 3 media blanks which increases the temporal resolution 1.3-fold compared to ACCESS v1 to approximately 32 CO_2_ uptake time-points per day.

**Figure 1.**
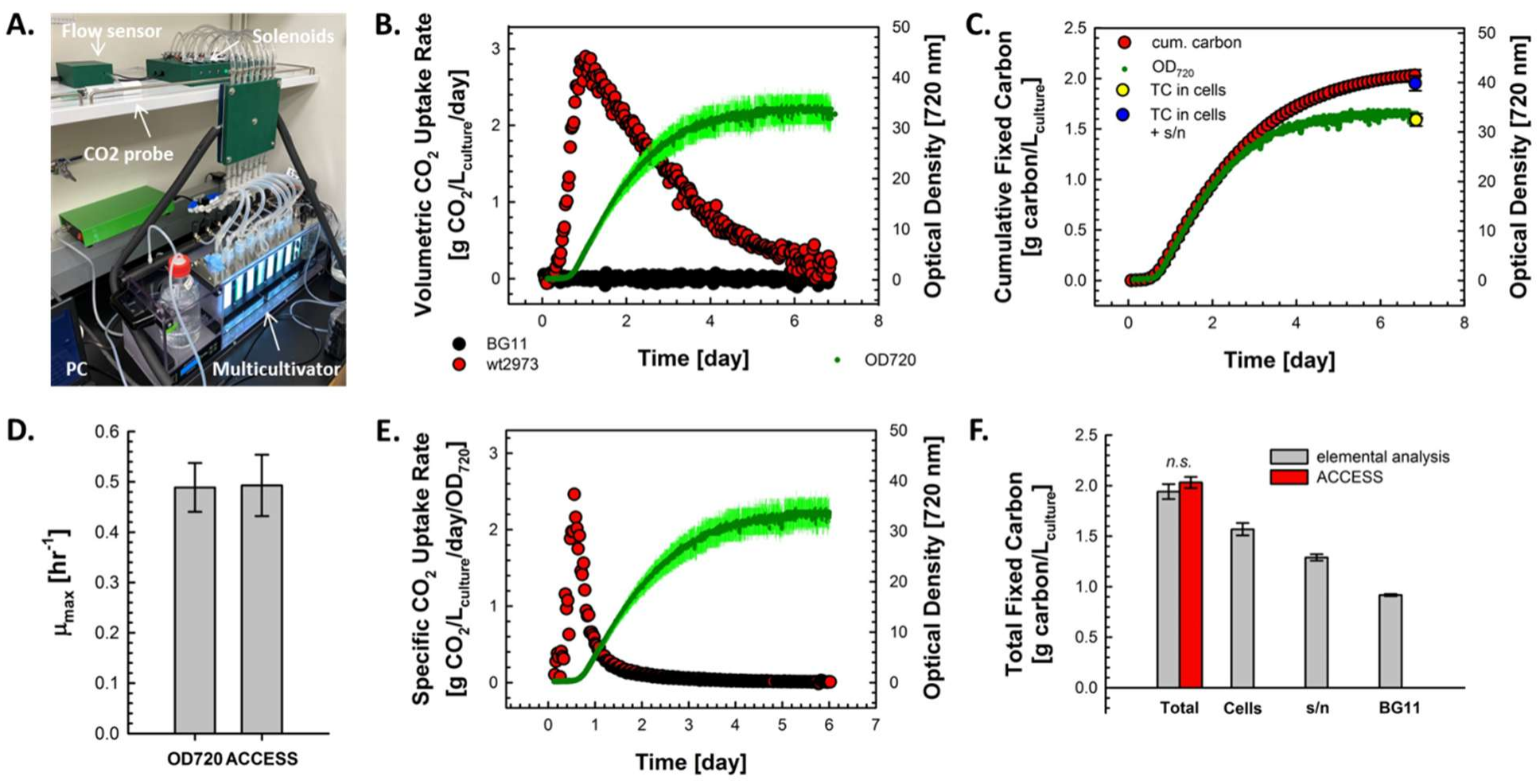
ACCESS v2. **A.** A photograph of ACCESS v2. The principle components of the system are indicated via labels. **B.** Volumetric CO_2_ uptake rate of wt2973 grown at 1% CO_2_ and 1000 µE m^-2^ s^-1^ (red circles) and BG11 baseline (black circles). Superimposed in the corrected optical density measurements from the multicultivator (dark green= mean OD_720_, light green= std. deviation). **C.** Cumulative fixed carbon, determined by integrating the area under the curve in (B.), (red circles). Superimposed in the corrected mean optical density measurements from the multicultivator (green line). Yellow circle represents the total carbon in the lyophilized cell pellet as determined by elemental analysis. Blue circle represents the total carbon in the cell pellet and supernatant as determined by elemental analysis. **D.** Maximum specific growth rate determined either by OD720 or from the cumulative fixed carbon data (ACCESS). **E.** Specific CO_2_ uptake rates, as determined by dividing the volumetric rates from (B.) by the corresponding OD_720_ value (within 1 min on average), are indicated by red circles. **F.** Total fixed carbon values from elemental analysis, n.s. not statistically significant. Error bars where indicated represent the standard deviations from the mean values of biological quadruplicates.

Identical to ACCESS v1, this second generation system still monitors CO_2_ levels and flow rates with an in-line infrared gas analyzer and flow sensor, respectively, downstream from the solenoid array. Likewise, an empty reference tube is still used to determine the CO_2-in_ levels fed to all the cultures, and media blanks are still included to set a CO2 uptake baseline (**Supplemental Figures 1-3**). Moreover, consistent with ACCESS v1, the primary output from ACCESS v2 is a volumetric CO_2_ uptake rate profile consisting of volumetric CO_2_ uptake rates from each of the cultures as a function of time with a baseline generated by setting the media blanks to zero throughout the duration of the experiment (**Figure 1B**). The cumulative area under this curve, after converting mass CO_2_ to mass carbon-12 for each culture sample, gives the averaged total amount of carbon fixed for the duration of the experiment (**Figure 1C**). A high resolution specific CO_2_ uptake rate profile is created by dividing the volumetric CO_2_ uptake rates by corresponding OD_720_ data points provided by the multicultivator (**Figure 1E**).

### Validating the Accuracy of ACCESS v2

To validate the accuracy of ACCESS v2, elemental analysis was performed on endpoint culture supernatants and lyophilized biomass of wild-type *Synechococcus sp.* UTEX 2973 grown under 1% CO_2_ and 1000 µE m^-2^ s^-1^ illumination. Consistent with ACCESS v1 [30], the total amount of fixed carbon determined by ACCESS v2 was not significantly different than that determined by elemental analysis (**Figure 1C, F**), indicating that volumetric CO_2_ uptake rates are indeed accurate. Interestingly, the amount of fixed carbon residing in the biomass correlated strongly with end point optical densities while the amount of fixed carbon in the biomass plus the carbon in the supernatant correlated strongly with the total amount of fixed carbon determined by ACCESS v2 (**Figure 1C**, blue and yellow circles). These strong correlations suggest that ACCESS v2 provides not only the total amount of fixed carbon but a partition estimate of the amount of biomass-associated carbon and secreted carbon. Additionally, a strong correlation was found between the high resolution cumulative fixed carbon “growth curve” and high resolution turbidity measurements from the multicultivator at early time points (**Figure 1C**). Consistent with this observation, maximum specific growth rates calculated from either OD_720_ data or cumulative fixed carbon data were essentially identical (**Figure 1D**). Taken together, ACCESS v2 therefore provides accurate high-resolution volumetric CO_2_ uptake rates, specific CO_2_ uptake rates, maximum specific growth rates independent of turbidity measurements, total fixed carbon, and an approximation of total secreted carbon.

### Specific and Volumetric CO2 Uptake Rates Strongly Correlate with Specific and Volumetric Growth Rates

It was previously shown that volumetric CO_2_ uptake rates provided by ACCESS correlated with volumetric growth rates, which accounts for the “shape” of the volumetric CO_2_ uptake curve [30]. However, low resolution turbidity measurements in that analysis reduced the certainty of this correlation as imprecise mathematical fits were used to suggest proportionality between the two independently determined rates [30]. Here, ACCESS v2 demonstrates unequivocally that cyanobacterial volumetric CO_2_ uptake rates are proportional to volumetric growth rates as a near perfect 1:1 relationship was observed during the volumetric growth rate acceleration phase up to the maximum, after which the rates decelerate monotonically and diverge, likely as a result of fixed carbon being secreted into the supernatant under the conditions tested (**Figure 2A**). To analyze the correlations related to specific CO_2_ uptake rates, we first employed a differential specific growth rate calculation, µ_diff_, by performing a 3 hr sliding window analysis on high resolution turbidity measurements generated by the multicultivator (**Supplemental Figure 7**). Specific CO_2_ uptake rates tracked strongly with a differential specific growth rates and reveal that the true exponential phase of wild type 2973, where the specific growth rate is both maximal and constant [31], occurs for a brief period of time at a low cell density (approximately 4-5 hrs, **Figure 2B, Supplemental Figure 7**). Taken together, rate calculations based on the high-resolution turbidity measurements from the multicultivator now fully explain the shapes of the ACCESS-generated CO_2_ uptake rate profiles: the volumetric CO_2_ uptake rate is directly proportional to the volumetric growth rate and the specific CO_2_ uptake rate is directly proportional to the specific growth rate. However, this one-to-one proportionality only persists when all fixed carbon remains biomass associated, and deviations from one-to-one proportions possibly indicate fixed carbon that is being secreted, however more research is required to illuminate this hypothesis.

**Figure 2.**
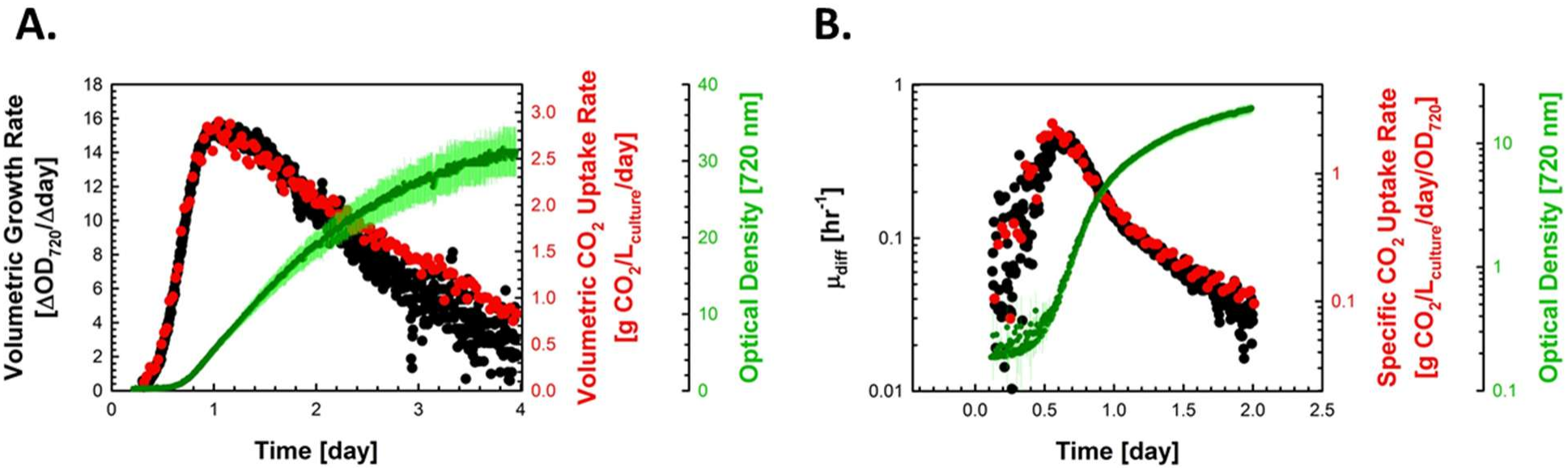
Correlations between ACCESS profiles and high-resolution growth rate profiles. The data in this figure come from the elemental analysis verified data set using wt2973 grown at 1% CO_2_ and 1000 µE m^-2^ s^-1^ illumination. **A.** Correlation between the volumetric growth rate and the volumetric CO_2_ uptake rate. Volumetric growth rate (black circles) was determined using a 12 hour sliding window from the mean OD_720_ values from the multicultivator (dark green circles). The volumetric CO_2_ uptake rate is shown in red circles. **B.** Correlation between the specific growth rate and the specific CO_2_ uptake rate. Specific growth rate (µ_diff_) is shown in black circles. Specific CO_2_ uptake rate is shown in red circles. Optical density values are shown in green circles. Light green represents the standard deviations from biological quadruplicates.

### ACCESS light titration of wild-type 2973

*Synechococcus elongatus* UTEX 2973 is one of the fastest growing cyanobacterial strains [13]. To quantify its CO_2_ fixing abilities with high temporal resolution we performed an ACCESS light titration experiment with wild-type 2973 grown at 38°C and 1% CO_2_. **Figure 3** reveals the volumetric CO_2_ uptake rates, cumulative fixed carbon, and specific CO_2_ uptake rates of wild-type 2973 grown in BG11 at 500, 1000, 2000, and 2795 µE m^-2^ s^-1^. The volumetric CO_2_ uptake rates of wild-type 2973 increase in proportion to the increasing light intensities, with significant increases in the maximum volumetric CO_2_ uptake rates observed between 500-2000 µE m^-2^ s^-1^ (**Figure 3A**). The highest volumetric CO_2_ uptake rate, 3.6 -/+ 0.2 g CO_2_/L_culture_/day, occurred at 2000 µE m^-2^ s^-1^. However, a photoinhibited phenotype was observed whereby the total biomass yield decreased at 2000 µE m^-2^ s^-1^ relative to the 1000 µE m^-2^ s^-1^ condition. This phenotype became more drastic at 2795 µE m^-2^ s^-1^ where both a reduced volumetric CO_2_ uptake rate and biomass yield was observed (**Figure 3A**). ACCESS revealed that the cumulative fixed carbon increased slightly from 500 to 1000 µE m^-2^ s^-1^, but then decreased at the higher light intensities along with biomass yields (**Figure 3B**). Additionally, these data sets suggest that a significant portion of fixed carbon is possibly secreted at 2000 µE m^-2^ s^-1^ as evidenced by the “gap” between the cumulative fixed carbon curve and the superimposed optical density curve. This gap was shown, using elemental analysis, to be comprised of the total carbon in the supernatant (**Figure 1C**). The maximum specific CO_2_ uptake rates slightly increased between 500 and 1000 µE m^-2^ s^-1^ but no further increases were observed at higher light intensities (**Figure 6C**). These data are consistent with the maximal specific growth rates which also showed a significant increase between 500 and 1000 µE m^-2^ s^-1^ but no further increases were observed at higher light intensities (**Supplemental Figure 8**). Even growing 2973 at 3% CO_2_ did not result in an increase in the maximal specific growth rate wild-type 2973 under these conditions. (**Supplemental Figure 8**).

**Figure 3.**
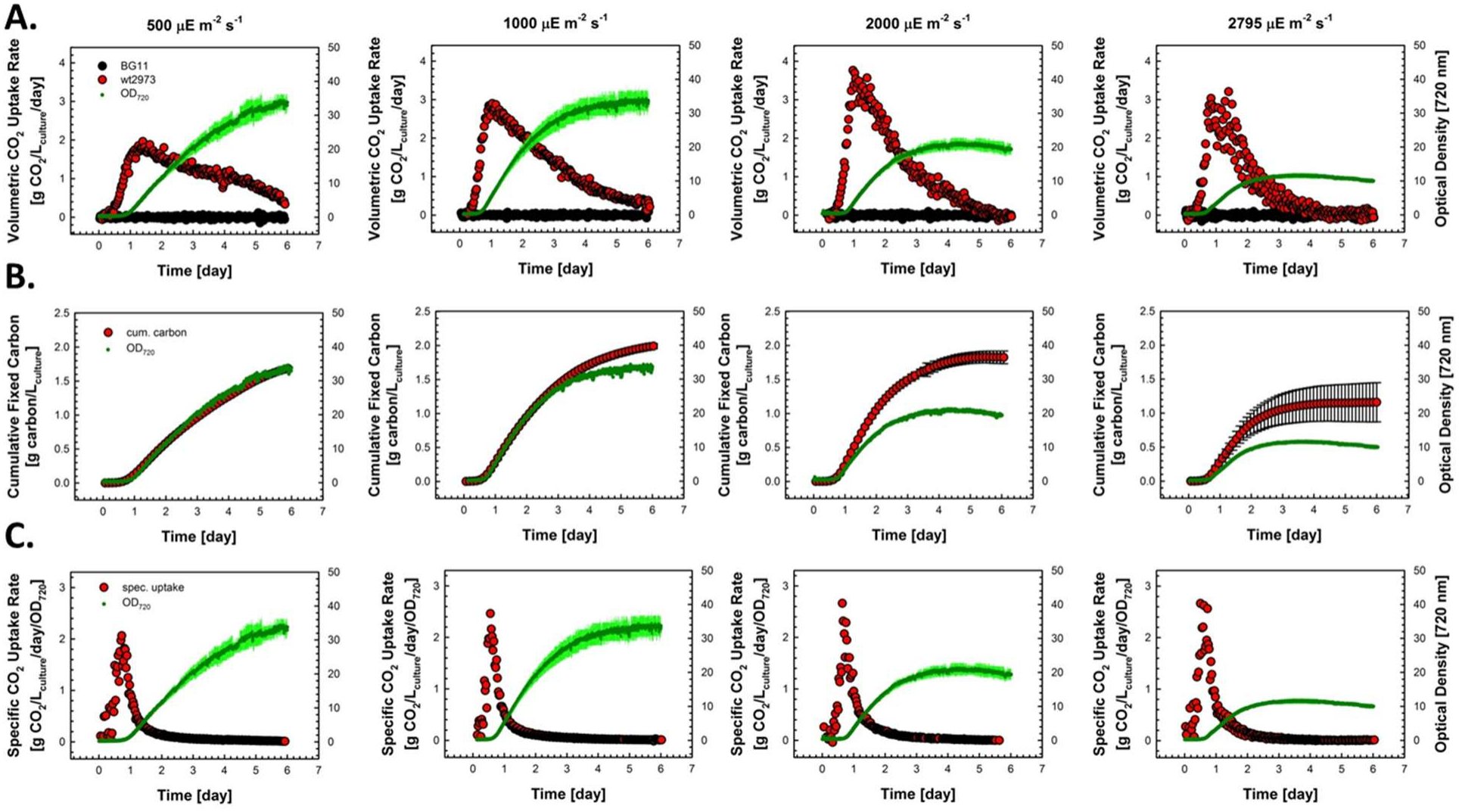
Light titration of wild-type 2973 at 1% CO_2_. **A.** Volumetric CO_2_ uptake rate profiles at indicated light intensities. BG11 baseline is shown in black, volumetric CO_2_ uptake rates are shown in red, left y-axis. Mean optical density values are shown in dark green, standard deviations are shown in light green, right y-axis. **B.** Mean cumulative fixed carbon at the indicated light intensities. Average cumulative fixed carbon is shown in red, left y-axis. Error bars represent standard deviations. X-error bars are included but are too small to be visualized. Mean optical density values are shown in dark green, right y-axis. Error bars omitted for clarity. **C.** Specific CO_2_ uptake rates at the indicated light intensities. Individual specific uptake rates are shown in red, left y-axis. Mean optical density values are shown in dark green, standard deviations are shown in light green, right y-axis.

### ACCESSing the sucrose production potential in UTEX 2973

ACCESS has the ability to provide bioproduction metrics such as maximum possible production rates, theoretical yield, maximum carbon consumption rates, as well as yields and rates with high temporal resolution in metabolically engineered cyanobacterial and algae strains that were heretofore difficult to obtain. Using these metrics, researchers can now gauge how well engineered strains are performing. To demonstrate this principle we sought to use ACCESS to assess the bioproduction parameters in a UTEX 2973 strain engineered to secrete sucrose (2973_cscB^+^ [32]).

In order to maximize sucrose production in 2973_cscB^+^ we used ACCESS data from **Figure 3** to determine the optimum production conditions. However, these data indicate a tradeoff between the maximum volumetric CO_2_ uptake rate and the amount of fixed carbon being diverted to probable overflow metabolites. The 2000 µE m^-2^ s^-1^ condition ostensibly represents the light intensity that corresponds to the fastest CO_2_ uptake rate, which in turn would imply the fastest sucrose production rate, however it is possible that a significant portion of fixed carbon is being diverted to extracellular pools which could potentially come at the cost of sucrose production. Therefore, we elected to use the 1000 µE m^-2^ s^-1^ condition to produce sucrose because it provided high CO_2_ fixation while minimizing potential extracellular carbon accumulation.

Sucrose production in 2973_cscB^+^ is dependent on two external inducers: 1.) IPTG to de-repress the sucrose permease, *cscB*, and 2.) NaCl to promote *de novo* sucrose synthesis in response to salt stress [33]. 2973_cscB^+^ has been shown to produce 8 g/L sucrose after 5 days in a 10 ml shake flask culture induced with 1 mM IPTG and 150 mM NaCl when grown at 250 µE m^-2^ s^-1^ and 0.5% CO_2_ [32]. However, considering ACCESS employs a bubble-tube format and the 1000 µE m^-2^ s^-1^ condition gives the highest CO_2_ uptake rates with the lowest amount of secreted carbon, we therefore sought to empirically determine the optimum induction parameters for sucrose production in 2973_cscB^+^ under these conditions. Towards this end, we grew 2973_cscB+ in standard ACCESS conditions, i.e. 60 ml media bubbled with 1% CO_2_ at 1 vvm, and titrated NaCl in the presence of 1 mM IPTG under a light intensity of 1000 µE m^-2^ s^-1^ (**Figure 4**). IPTG and NaCl were added in the late logarithmic phase and caused a growth defect relative to an un-induced control culture (**Figure 4A,B**). A complete growth arrest was observed within approximately 24-48 hours after the addition of 150 mM and 175 mM NaCl as determined by volumetric growth rate quantification at 24-hr resolution (**Figure 4C**). In contrast, the addition of 100 mM and 125 mM NaCl caused a growth arrest at the same time as the un-induced control, approximately 4.5 days after induction (**Figure 4C**). Volumetric sucrose titers were highest in the 125 mM NaCl condition (**Figure 4D**) but specific sucrose titers were highest in the 150 mM NaCl condition (**Figure 4E**).

**Figure 4.**
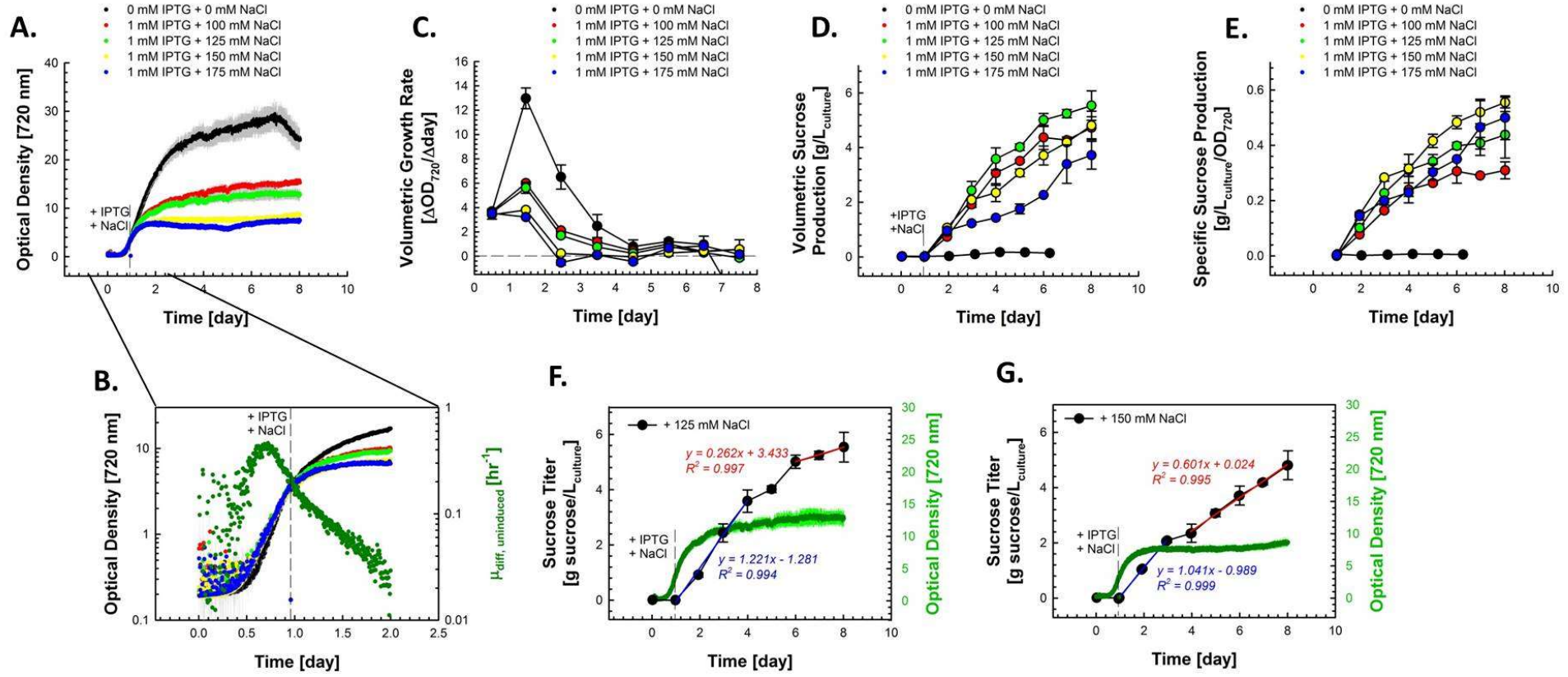
Sucrose production from 2973_cscB^+^ in a Multicultivator as a function of external NaCl. All experiments were performed with 2973_cscB^+^ in 60 ml BG11+N containing 20 µg/ml kanamycin bubbled at 1 vvm with 1% CO_2_ and exposed to a light intensity of 1000 µE m-^2^ s-^1^. **A.** Growth curves. Black is the un-induced control, grey error bars represent the standard deviations from biological quadruplicate. The remaining cultures were induced with 1 mM IPTG and the indicated concentrations of NaCl at the indicated time point denoted by the hashed line. **B.** A zoom-in of the exponential phase of A. Dark green circles represent the differential specific growth rate of the un-induced control (µ_diff,uniduced_, right y-axis). **C.** Volumetric Growth rates determined at a frequency of 1/day. **D.** Volumetric sucrose production determined by analysis culture supernatants at the indicated time point with the Megazyme Sucrose Kit. **E.** Specific sucrose production determined by dividing the sucrose titers in D. with the OD_720_ values from A. **F.** Growth and sucrose production of the 125 mM condition. **G.** Growth and sucrose production of the 150 mM condition. Blue linear regressions represent the growth-coupled sucrose production rate. Red linear regressions represent the growth-decoupled sucrose production rate. Error bars represent the standard deviations from the mean values of biological duplicates.

Interestingly, there appears to be two types of sucrose production phases in this experimental setup: 1.) a dominant growth-coupled sucrose production phase, typified by the 125 mM NaCl condition (**Figure 4F**), and 2.) a dominant growth-decoupled sucrose production phase, typified by the 150 mM NaCl condition (**Figure 4G**). In the former, a sucrose production rate of approximately 1.2 g sucrose/L/day was observed while the volumetric growth rate was positive (**Figure 4F**, blue linear regression), after which the volumetric growth rate drops to near zero and a second growth-decoupled sucrose phase begins that produces sucrose at a reduced rate of approximately 262 mg/L/day (**Figure 4F**, red linear regression). In the latter, a shorter growth-coupled sucrose production phase occurs while the volumetric growth rate is positive that produces sucrose at approximately 1.0 g sucrose/L/day (**Figure 4G**, blue linear regression) but when the volumetric growth rate drops to near zero a second phase occurs that produces sucrose linearly at a rate of approximately 601 mg/L/day (**Figure 4G**, red linear regression).

We highlight these distinctions because a growth-decoupled sucrose production phenotype without the use of a genetic growth-arrest switch [34] represents a unique bioproduction scheme that could theoretically lead to economically viable product titers if the growth arrested state can be maintained for extended periods of time [35]. Therefore, we chose to analyze this condition using ACCESS v2. Towards this end we performed two ACCESS experiments: 1.) 2973_cscB^+^ without IPTG and NaCl as an un-induced control experiment, and 2.) 2973_cscB^+^ induced during mid-log phase with 1 mM IPTG and 150 mM NaCl (**Figure 5**). The volumetric CO_2_ uptake rate of 2973_cscB^+^ without induction reached a maximum volumetric CO_2_ uptake rate of 2.77 +/- 0.12 g CO_2_/L_culture_/day and decayed monotonically back to baseline within 6 days at which point the culture entered a stationary phase (**Figure 5A**). Strong correlations were observed between the total amount of fixed carbon from 2973_cscB^+^ and OD_720_ values during the first 48 hours of growth (**Figure 5B**) while less than 5% of total fixed carbon was allocated to sucrose (**Figure 5C**). In contrast, the volumetric CO_2_ uptake rate of 2973_cscB^+^ induced with 1 mM IPTG and 150 mM NaCl at mid-log phase reached a maximum 2.67 +/- 0.19 g CO_2_/L_culture_/day (*p=0.434* un-induced vs. induced, Student’s t-test, normally distributed, equal variance, *n=4*) and decayed monotonically to < 1 g CO_2_/L_culture_/day at which point the cells entered a growth arrested state where the volumetric CO2 uptake rate increased to a second maximum of 1.33 +/- 0.04 g CO2/L_culture_/day before slowly decaying monotonically back to baseline by day 12 (**Figure 5D**). The growth arrested state of 2973_cscB^+^ under these conditions persisted for approximately 8 days during which time the cells remained a healthy green color, continued to fix CO_2_ at an average rate of approximately 1 g CO_2_/L_culture_/day, and secreted sucrose at a linear rate of 0.71 g sucrose/L_culture_/day ultimately producing approximately 6 g/L sucrose (5.68 g/L), after which CO_2_ uptake and sucrose production ceased and the cultures bleached out by day 12 (**Figure 5D**). 2973_cscB^+^ induced to produce sucrose fixed a total of 2.96 +/- 0.08 g carbon over the course of the experiment, a 1.62-fold increase compared to the total amount of 1.83 +/- 0.10 g carbon fixed in the un-induced control (**Figure 5E**). The total amount of fixed carbon allocated to sucrose reached as high as 85 +/- 3.48 % (on day 8) but averaged 79.3 +/- 4.83 % in the growth arrested state (days 3-9, inclusive, **Figure 5F**). CO_2_ uptake on a per cell basis became significantly higher in induced cultures relative to un-induced cultures approximately 12 hours post-induction, and continued to remain higher for the duration of the experiment (**Supplemental Figure 9**) consistent with the observation that sucrose production increases photosynthetic efficiency by acting as a NADPH and ATP consuming sink [36, 37].

**Figure 5.**
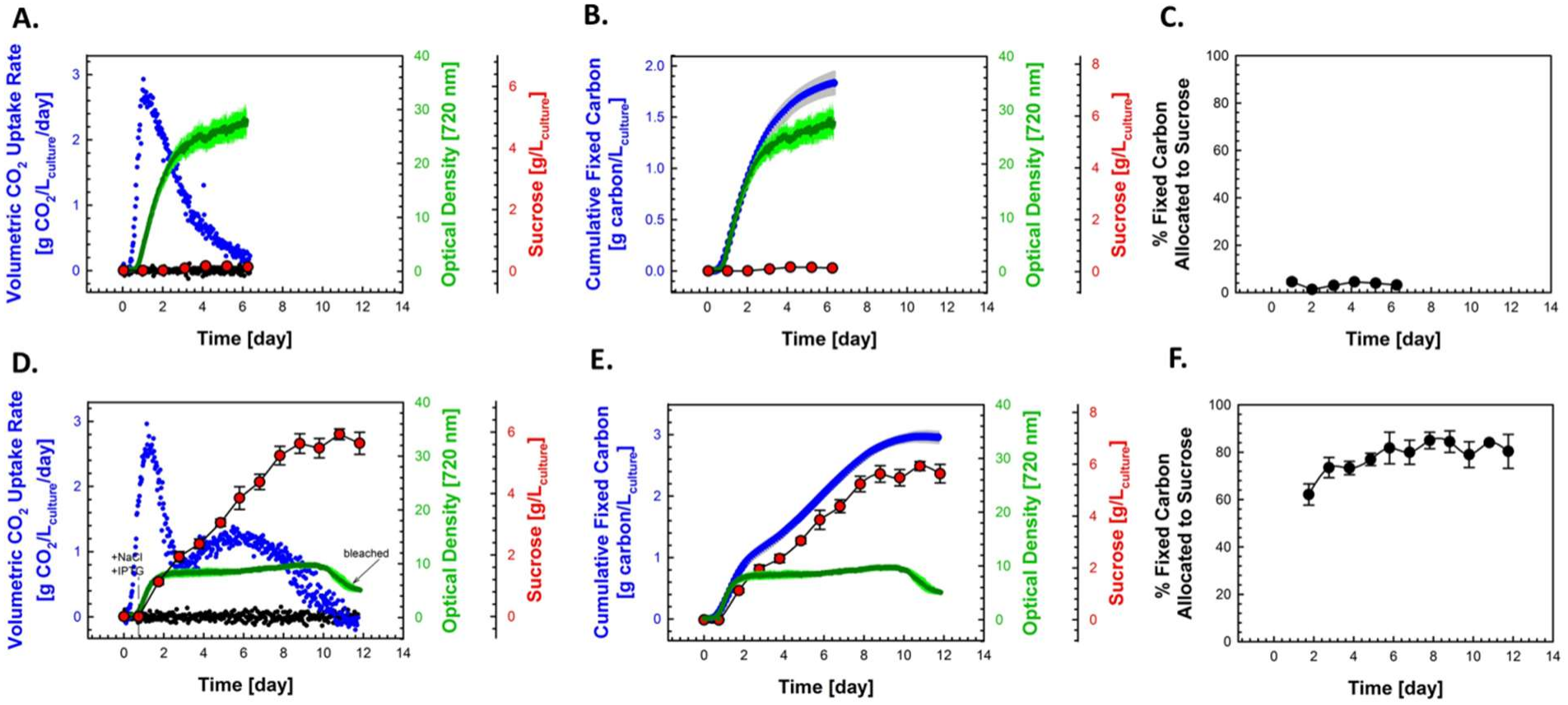
ACCESS analysis of sucrose production in 2973_cscB^+^. **A., B., C.,** ACCESS data from 2973_cscB^+^ un-induced control. **D., E., F.,** ACCESS data 2973_cscB^+^ induced with 1 mM IPTG and 150 mM NaCl at the indicated time point. **A. and D.** Volumetric CO_2_ uptake rates (blue), mean optical density, and sucrose titers (red). Black dots represent the baseline volumetric CO_2_ uptake rates from the media. **B. and E.** Cumulative Fixed carbon (blue), mean optical density, and sucrose titers (red). **C. and F.** % fixed carbon allocated to sucrose was determined by calculating a theoretical yield if all fixed carbon was diverted to sucrose. In D. the point in the growth phase when the cultures were induced is indicated by a hashed line. The point when the culture bleached out is indicated by ‘bleached’. Error bars in all graphs represent the standard deviations from the mean values of biological quadruplicates.

## Discussion

A great deal of time and resources has been spent engineering cyanobacterial strains to produce fuels and chemicals directly from light and CO_2_, analogous to heterotrophic systems, as potential technological candidates for carbon-neutral chemical production. However, unlike heterotrophic production systems, the vast majority of these cyanobacterial reports do not quantify the amount of carbon consumed to make these products which renders it difficult to ascertain either the efficiency/inefficiency of production or offer potential next-step solutions to improve titers, rates, or yields. In fact, the amount of CO_2_ that is fixed by these organisms under described conditions is either largely unknown or can only be estimated based on the % carbon in the biomass [38]. This is largely due to the fact that the determination of CO_2_ uptake rates in phototrophic organisms remains mostly dependent on *ex situ* carbon uptake assays employing various means for assaying the uptake of carbon either by mass spectrometry [39, 40], C14-labeling [41], or indirectly via O_2_ evolution [42]. Additional methods have been adapted from “gas exchange” measurements in plant leaves to aqueous phototrophic cultures [43], however this technique still constitutes an *ex situ* assay where a sample has to be removed from an actively growing culture, processed, and assayed [44, 45] rendering the carbon uptake parameters generated by the methods only applicable to a single discrete point in the culture. Obtaining accurate carbon uptake values through multiple time points in the culture using any of these *ex situ* methods would therefore be laborious and resource intensive. The Automated Carbon and CO_2_ Experimental Sampling System (ACCESS) operates via an analogous gas exchange mechanism, i.e. by determining the difference in the CO_2_ mass transfer rates entering and exiting a cell-suspension using infrared gas analyzer and a flow sensor, however it represents an *in situ* uptake assay where no samples are removed, processed and assayed for carbon uptake. Furthermore, the autosampling nature of ACCESS allows higher temporal resolution compared to single-time point experiments which afford novel insights into CO2 uptake dynamics that were heretofore difficult to obtain. ACCESS achieves this through a unique and discontinuous, “loop-based” automated sampling method that diverts the off-gas from a set of bubble tubes into a single gas analyzer and flow sensor using an Arduino-regulated solenoid array. Since this method has broad applicability in determining *in situ* CO_2_ uptake rates and the total fixed carbon in phototrophic cultures across a wide array of settings, at larger scales, or analyzing different gases such as oxygen evolution or nitrogen uptake in diazotrophs, it therefore warrants further discussion here.

A key finding in the development of this “loop-based” discontinuous method was 1.) the realization of the degree of fluctuation from the incoming CO_2_ levels (**Supplemental Figure 2**) and 2.) the absorption of CO_2_ in un-inoculated media (**Supplemental Figure 3**). Therefore, in addition to sequential and discontinuous sampling of the CO_2_ levels and flow rates of actively growing cultures, an empty reference tube and media blanks were included in the sampling set to correct for the fluctuations in the incoming CO_2_ levels and the absorption of CO_2_ into the media, respectively. Thus, the CO_2_ levels and flow rates from a complete set of samples (i.e. CO_2(in)-ref_, media blanks, cultures) is determined by sequentially sampling the off-gas of each tube in a multicultivator for a discrete period of time (15 min) and then repeating this sampling sequence. This constitutes a loop. The CO_2(in)_ value at the beginning of each loop (determined by the empty reference tube) is used for all CO_2_ uptake determinations within that loop (see Supplemental Methods for a more detailed description). A loop lasts for 2 hrs and 47 mins and the % change in the CO_2(in)_ reference between successive (*i*, *i+1*) loops is evaluated in every experiment as a quality control mechanism. The primary output from this sampling method is a volumetric CO_2_ uptake rate profile with high temporal resolution (**Figure 1B**, ca. 32 time points/day) consisting of volumetric CO_2_ uptake rates from 4 independent cultures and a media baseline from 3 independent media blanks with each data point within a loop off-set by 19 minutes. The cumulative area under this uptake curve, after converting mass CO_2_ to mass carbon, gives the average total amount of fixed carbon (n=4) with high resolution and endpoint time points are not significantly different from the total carbon levels determined by elemental analysis (**Figure 1C,F**) indicating that the volumetric CO_2_ uptake rates are indeed accurate. Taken together, ACCESS is therefore both a novel sampling device and a novel sampling method.

The first ACCESS build (ACCESS v1) also gave accurate volumetric CO_2_ uptake rates with the accuracy verified by elemental analysis [30], however ACCESS v1 produced noisy data sets and lacked high resolution turbidity measurements which prevented the determination of high resolution specific CO2 uptake rates. ACCESS v2 was constructed that overcame these issues by the using a Multicultivator which afforded more precise flow rate controls and provided high resolution turbidity measurements. The more relatively precise flow rate controls reduced the noise of ACCESS by a factor of 2 (**Supplemental Figure 4**), increased the sensitivity by a factor of 3 (**Supplemental Figure 5**), and provides, for the first time, high-temporal resolution specific CO_2_ uptake rates (**Figure 1E)**.

The high temporal resolution specific CO_2_ uptake profiles suggests that two distinct physiological CO_2_ uptake states are present in actively growing cyanobacterial cultures: 1.) a maximum specific CO_2_ uptake rate that corresponds to the maximum specific growth rate, and 2.) a maximum volumetric CO_2_ uptake rate that corresponds to the maximum volumetric growth rate (**Figure 2**). These two states occur at different times in the growth phase (**Supplemental Figure 11**) and have implications for setting the optimal parameters for continuous phototrophic production in a turbidostat (see supplemental for discussion) as well as the optimum conditions for growth-arrested product secretion. For example, if biomass production is to be optimized then the turbidostat should be set to the cell density that corresponds to the maximal specific CO_2_ uptake rate, but if secreted-product production is to be optimized the turbidostat should be set to the cell density that corresponds to maximal volumetric CO_2_ uptake rate. In the case of a growth-arrested product secretion scheme the optimum growth-arrested cell density should likewise be set to the cell density that corresponds to the maximum volumetric CO_2_ uptake rate.

To demonstrate the broader utility of ACCESS we identified conditions that maximize volumetric CO_2_ fixation, biomass accumulation, while minimizing possible extracellular carbon accumulation in UTEX 2973 (**Figure 3**) and applied this information towards sucrose production in 2973_cscB+. We observed a growth-arrested, sucrose producing phenotype in 2973_cscB+ under the conditions of 1% CO2, 1000 µE m^-2^ s^-1^ when 150 mM NaCl was added during the exponential phase (**Figure 4**). We then analyzed this growth-arrested sucrose producing state using ACCESS (**Figure 5**). The growth-arrested culture maintained sucrose production for approximately 8 days while continuously fixing CO2 at a rate of approximately 1 g CO_2_/L/day after which ca. 6 g/L sucrose was produced and the CO2 fixation rate decreased back down to baseline as the cultures bleached out by day 12 (**Figure 5E**). During the continuous sucrose production phase approximately 80% of the fixed carbon was allocated to sucrose (**Figure 5F**). We speculate that the reasons for the duration of growth-arrested sucrose production could possibly be attributed to ROS generation, protein damage, reduced protein turnover due to reduced *de novo* protein synthesis, and the half-life of essential cellular components as a result of these compounding factors, however extensive further investigations are required to shed light on this hypothesis. A clever growth arrested production scheme to continuously produce lactate in *Synechocystis sp.* PCC 6803 was investigated using transcriptomics and a number of key processes were found to be dysregulated due to growth arrest including ATP homeostasis, ribosomal copy number, and nutrient transport in addition to an up-regulation general stress response genes like heat-shock and chaperones [46]. Such an analysis is the beyond the scope of this study but we hope to shed light on our growth-arrested sucrose production phenotype with similar techniques coupled to the use of ACCESS. For example, ACCESS not only makes it clear that the maximum CO_2_ fixing capabilities during the growth-arrested sucrose-producing state are much less than an actively growing culture but that there is a dynamic nature to the CO2 fixation during the growth arrest which manifests as a second peak in the volumetric CO2 uptake profile (**Figure 5D**). Moreover, at the mean growth-arrested optical density of 8.8 OD720 units in a non-growth arrested state a maximum volumetric CO_2_ uptake rate of 2.58 g CO2/L_culture_/day is observed. This value serves as a target volumetric CO_2_ uptake rate to gauge the effectiveness of further genetic modifications. Since the peak volumetric CO_2_ uptake rate occurs for a brief period of time, it would have been difficult if not impossible to obtain this information in the absence of ACCESS. Such is the utility of ACCESS in phototrophic bioproduction schemes.

## Materials and Methods

A full description of construction and operation of ACCESS v2 along with a parts list is provided in supplemental information. Briefly, the off gas ports from the Multicultivator (MC1000-OD-CW-60, ID#PSI27144, Photon Systems Instruments, Czech Republic) were connected in-line via a custom built cold-plate condenser to a series of mini solenoids regulated by an Arduino microcontroller. The circuitry and custom script controlling the solenoids were provided previously [30]. In the absence of activation the off-gas exits unimpeded out of the solenoid but during activation (sampling) the off-gas is diverted to an in-line flow sensor (D6F-P0010A1, Omron Electronics, Inc.) and an inline IR gas analyzer (Vaisala GMP 252 CO2 probe, Indigo 80 indicator). CO2 values and flow rates values were synchronized and recorded 1/min.

D6F-P flow sensor was calibrated using an Agilent Crosslab CS flow meter connected directly to the off-gas ports of the multicultivator tubes using BG11 blank medium over a dynamic range of 10-120 ml/min (R^2^=0.999).

Wild type *Synechococcus elongatus* UTEX 2973 and 2973_cscB+ were cultured exclusively in BG11 media. 2973_cscB+ was cultured in the presence of 20 ug/ml kanamycin for all experiments. 1% CO_2_ feeds distributed to the Multicultivator were set using mass flow controllers (Qubit Systems, Inc.) and tuned using the Vaisala IR gas analyzer.

Volumetric growth rate (**Figure 2**) was calculated using a 12-hour sliding window for both the time [days] and OD_720_ values and plotting △OD_720_/△day as a function of the 12-hour averaged time value.

Elemental analysis was performed on end point cultures of wt2973 grown at 1% CO_2_ and 1000 µE m^-2^ s^-1^ (**Figure 1**). 25 ml of cultures were centrifuged at 8,000 x g for 10 min and supernatants were carefully removed. Pellets were frozen at -80°C and lyophilized. Total carbon in the cell pellets was determined using a Shimadzu SSM-5000A TC analyzer (43.66 +/- 1.08 % C-12, n=4) and total carbon in supernatants and BG11 blank were determined using a Shimadzu TOC-L analyzer.

Sucrose was determined by assaying clarified culture supernatants using the Megazyme Sucrose Assay (Megazyme) with sucrose standards prepared fresh in BG11 for each assay. This sucrose kit typically gave a dynamic range of 1000-7.8 mg/L sucrose. Culture supernatants outside of this range were diluted 1:10 in BG11.

% Fixed carbon allocated to sucrose was determined by calculating a theoretical sucrose yield if 100% of cumulative fixed carbon was allocated to sucrose at each time point, dividing the empirically determined sucrose values by this value and multiplying by 100.

Specific CO_2_ uptake was determined by dividing the volumetric CO_2_ uptake rates by a corresponding OD_720_ time point using a nearest neighbor method. On average, the nearest neighbor values between volumetric CO_2_ uptake rates OD_720_ values for a typical data set was within 1 min 12 seconds +/- 45 seconds (n=4).

## Data Availability

All data is available upon request.

## Acknowledgements

We would like to thank Max Schubert for relaying to us from the manufacturer the OD_720_-correcting equation for the multicultivators.

## Author Contributions

C.M.J conceptualized the study and performed the experimental investigation. H.B.P provided funding, resources, and technical support for the study. The original draft was written by C.M.J. Both authors contributed to the review and editing process.

