## Supplemental for "High-resolution Carbon Uptake Profiling Reveals Growth-decoupled Sucrose Production in the Cyanobacterium *Synechococcus elongatus* UTEX 2973"

### ACCESS v2 overview

A second generation ACCESS system (ACCESS v2) was constructed (**Supplemental Figure 1A**) identical to the first generation (ACCESS v1)[1] but with the following modifications. First, a Multicultivator (MC1000-OD-CW-60, ID#PSI27144, Photon Systems Instruments, Czech Republic) was employed on a laboratory benchtop as opposed to custom made bubble tubes residing in an environmental growth chamber as was the case for ACCESS v1. Second, the housing for the Arduino and the solenoid circuitry was constructed from a custom designed 3D printed box (*.stl files for all 3D printed components are included herein) with LEDs installed on the front face to indicate which tube is being sampled at any given time. Third, a Vaisala GMP252 $CO_2$ probe and Indigo80 indicator were used for ACCESS v2 as opposed to a Vaisala GMP70 CO2 probe and M170 indicator in ACCESS v1 which now allows for near unlimited recording time as well as instantaneous temperature recordings. Fourth, a 3D printed box was constructed to house the D6F-P flow sensor. Lastly, we noticed that significant condensation occurred with the initial build of ACCESS v2 at the mini solenoids likely due to the temperature differential between the multicultivator and the room. Since the condensation could decrease the operational lifetime of the mini solenoids, flow sensor and IR gas analyzer, we custom built a cold plate condenser that sits in between the off-gas ports of the multicultivator tubes and the mini solenoids. The off-gas from each multicultivator tube now travels through an aluminum tube (3/8" OD Seamless Aluminum Round Tube, 0.04" Wall x 12") in contact with an aluminum plate (8 x 8 x 1/8 Inches Thickness, 3mm) that is cooled via contact with serpentine PVC tubing emanating from a chilled water bath set at $2^oC$ (Fisher Sci Isotemp 3016). To trap the condensation a series condensation collection tubes were constructed via Y-shaped barbed connectors terminating in a condensation release valve (Inline Shut Off Ball Valve 3/8 inch OD). No condensation was observed at the mini-solenoids after implementation of the cold-plate condenser.

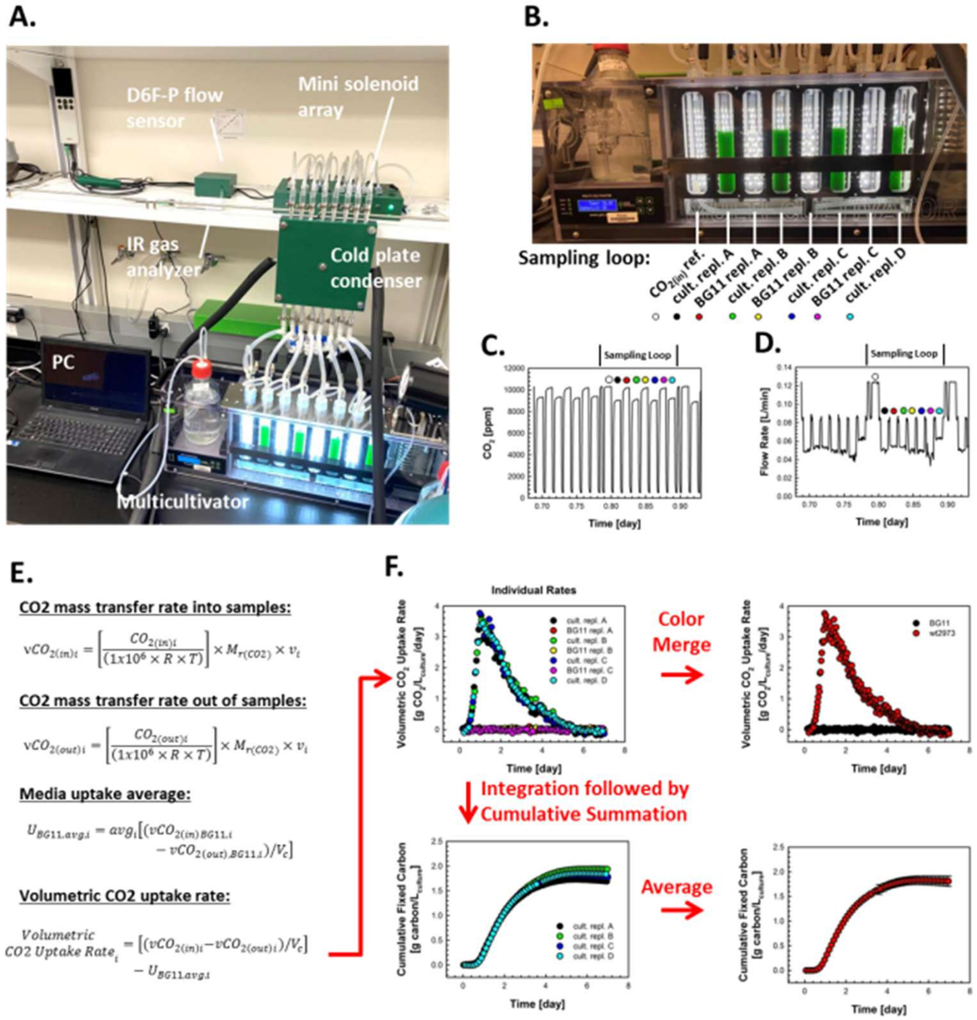


**Supplemental Figure 1. ACCESS overview and data processing.** **A.** A photograph of ACCESS v2. The off-gas ports from multicultivator tubes are connected to a mini solenoid array via a cold-plate condenser chilled by a water bath (water bath not shown). In the absence of activation the off-gas from each tube exits unimpeded from each mini-solenoid. However, during sampling, the off-gas from a tube is directed to a reverse-gang valve where it is the sampled by an inline D6F-P flow sensor and IR gas analyzer. The cold plate condenser, solenoid circuitry housing and D6F-P flow sensor housing were constructed using a 3D printer. The PC is used to record the flow rates from the D6F-P flow sensor **B.** Sampling loop description. Tubes are set up as indicated for every ACCESS experiment and sampled in sequential order for 15 min going from left to right. In between samples a purging solenoid is activated for 4 min to sample room air in order to delineate samples. **C.** Example of raw $CO_2$ data from ACCESS for a typical sampling loop. **D.** Example of raw flow rate data from ACCESS for a typical sampling loop. **E.** Equations used to determine the volumetric $CO_2$ uptake rate. $CO_{2(in)i}$ is determined by measuring the $CO_2$ value in the empty reference tube ($CO_{2(in)}$ ref.) once every 3 hours (once per loop), $M_{r(CO2)}$ is the molecular weight of $CO_2$, $v_i$ is the flow rate determined by measuring the flow rate in each sample, $R$ is the universal gas constant, $T$ is the temperature determined empirically using the Vaisala IR gas analyzer. $CO_{2(out)i}$ is determined by measuring the $CO_2$ value in the off-gas of each sample. To set the baseline, the volumetric $CO_2$ uptake rates of the media ($U_{BG11}$) are averaged for each sampling loop. $V_c$ is the volume of the culture/media blanks. **F.** Individual volumetric $CO_2$ uptake rates are color coded as indicated. Culture and media samples, n=4 and n=3, respectively, are color-merged for main text figures. The area under the curve for each uptake rate is calculated using the point-slope method of integration, a cumulative summation represents the cumulative fixed carbon after accounting for the molecular weight fold-change between $CO_2$ and carbon-12. These values are then averaged for main text figures. The data in this figure are derived from wt2973 grown at 2000 $\mu E\ m^{-2}\ s^{-1}$ and 1% $CO_2$.

#### ACCESS v2 data collection and processing

ACCESS acquires data by way of an Arduino controlled mini solenoid array that sequentially samples, for 15 minutes, the off-gas of: 1.) an empty tube that serves as the CO2-in reference, 2.) 4 culture tubes representing biological quadruplicates and 3.) 3 media blank tubes used to set the baseline (**Supplemental Figure 1B**). This group of tubes is arrayed in a discrete sequence (see **Supplemental Figure 1B** for the sequence) and sequential sampling of this sequence constitutes one sampling “loop”. This sampling loop then repeats for the duration of the experiment. The CO2-in value at the beginning of each sampling loop is used for all $CO_2$ mass transfer calculations within that loop. Since the CO2-in value fluctuates over the course of a typical experiment (see **Supplemental Figure 2** for an example) it is important with regards to the accuracy of ACCESS that the CO2-in value remains relatively constant between loops. Indeed, loop-to-loop variation of CO2-in is typically on the order of less than 1% (**Supplemental Figure 2**) which is an acceptable margin of error that still gives rise to accurate total carbon levels as determined by elemental analysis. Loop-to-loop CO2-in variation is analyzed for every experiment as a quality control mechanism.

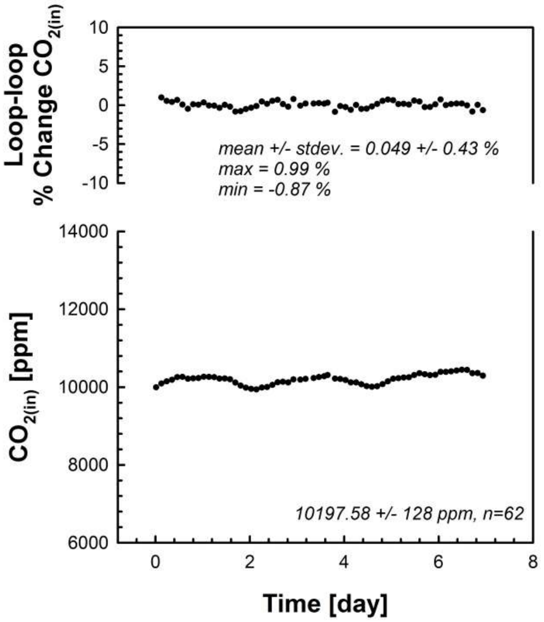


**Supplemental Figure 2. Loop-loop variation and fluctuations of $CO_{2(in)}$.** This is a representative empirical data set derived from wt2973 grown at 2000 $\mu E$ $m^{-2}$ $s^{-1}$ and 1% $CO_2$, used to generate the plots in Figure 3 and Supplemental Figure 1. The bottom plot is the $CO_{2(in)}$ value sampled at the beginning of every loop and is used to determine all the $CO_2$ mass transfer calculations within that loop. The bottom value is the mean +/- the standard deviation over the entire course of the experiment. The top plot is the % change in $CO_{2(in)}$ from one loop (i) to the next loop (i+1). The statistics of the loop-loop variations are indicated.

In between samples, a purging solenoid is activated to flush the IR gas analyzer with air for 4 min at ca. 100 ml/min, and to allow the user to easily distinguish between samples when processing the data (**Supplemental Figure 1 C,D**). Lastly, a 5 min CO2-in pulse is used to demarcate the beginning of a new loop. A typical raw data set, when visualized over ca. 6 hrs, looks like **Supplemental Figure 1C, D**. Based on the equilibration metrics from ACCESS v1 [1], the last 5 minutes of the CO2 and flow rate sampling period are averaged for all samples, i.e. CO2-in ref., cultures, and media blanks. The time [day], $CO_2$ level [ppm], flow rate [L/min], and temperature [$^{o}$C] for each sample are parsed, collated and manually entered into a spreadsheet which performs the calculations shown in **Supplemental Figure 1E**. The calculations for the volumetric CO2 uptake rates remain unchanged compared to ACCESS v1. Briefly, the mass transfer equations for CO2 entering and exiting each sample are essentially identical except the CO2 level from the empty reference tube is applied in the equation used to calculate CO2-in ($\nu CO_{2(in)I}$, **Supplemental Figure 1E**). The flow rates in both equations are simply the flow rates exiting each sample. To set the baseline, the volumetric CO2 uptake rate of the media blanks is averaged and this average value is subtracted from all uptake values, including the media blanks themselves giving rise to an average zero value for the duration of the experiment. This is an absolute requirement due to the appreciable CO2 absorption in the media as seen in **Supplemental Figure 3**. Finally, the Volumetric CO2 Uptake Rates are the difference between $\nu$CO2-in and $\nu$CO2-out normalized to volume of the culture (typically 60 ml) after subtracting the volumetric CO2 uptake rate of the media blanks [1].

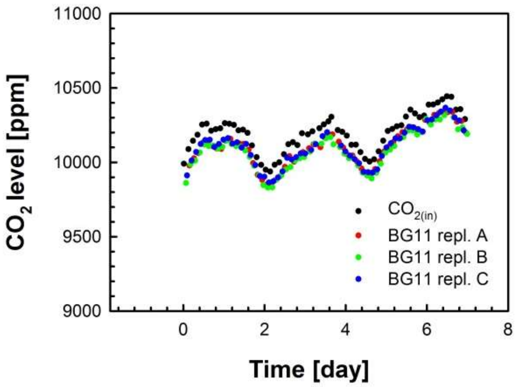


**Supplemental Figure 3. Absorption of CO2 into BG11 media.** This is a representative empirical data set derived from wt2973 grown at 2000 $\mu E\ m^{-2}\ s^{-1}$ and 1% $CO_2$, used to generate the plots in Figure 3 and Supplemental Figure 1 and 2. Note the Y-axis is more zoomed-in compared Supplemental Figure 2.

At this point, each individual culture’s volumetric CO2 uptake rate can be plotted (see **Supplemental Figure 1F** for an example). For the main text figures we color merged all four samples because we feel this is a more representative picture of the actual volumetric CO2 uptake rate profile. An averaged volumetric CO2 uptake rate profile could also be generated consisting of a single “loop” average rate with an x-error bar represented by the standard deviation of all 4 culture time points within a loop, i.e. 49.1 min or 0.034 days. We found that this method is only useful in performing comparative statistical analysis between strains, the total duration of carbon fixation over the entire growth phase of the culture, or for determining maximum rates.

The cumulative area under the curve is determined by the point-slope method of integration and also remains unchanged compared to ACCESS v1 [1]. Each culture’s cumulative fixed carbon is then averaged for the main text figures, +/- the standard deviation.

#### ACCESS v2 has reduced system noise, increased sensitivity, and a higher temporal sampling resolution

It became apparent that the noise in the data sets from ACCESS v2 was significantly reduced compared to the noise in the data sets generated from ACCESS v1. This can be visualized by the tighter groupings of

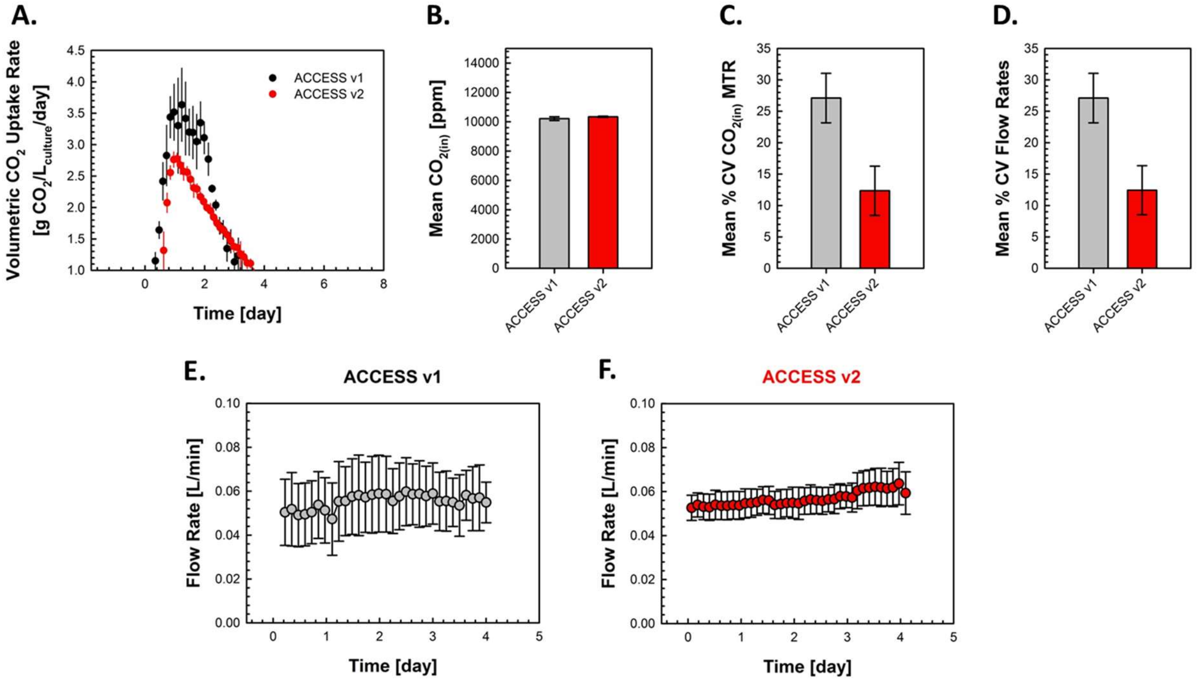


**Supplemental Figure 4. Reduction in system noise in ACCESS v2.** For this analysis the data sets that were used to validated ACCESS v1 and ACCESS v2 with elemental analysis were used. **A.** The mean volumetric $CO_2$ uptake rate data sets used to quantify noise from ACCESS v1 (generated using PCC 7002) and ACCESS v2 (generated using UTEX 2973). **B.** The mean $CO_{2(in)}$ values for both data sets. **C.** The mean % coefficient of variation (% CV) determined from the $CO_{2(in)}$ mass transfer rates (MTR) for both data sets. **D.** The mean % CV of the flow rates for both data sets. **E.** The mean flow rates for ACCESS v1 validating data set, error bars represent the standard deviations from the means of biological triplicates. **F.** The mean flow rates for ACCESS v2 validating data set, error bars represent the standard deviations from the means of biological quadruplicates.

the volumetric CO2 uptake rates from the culture replicates as well as a tighter grouping of media baseline compared to ACCESS v1. To quantify these differences and to pinpoint the origin of the noise we compared the data sets between ACCESS v1 and ACCESS v2 that were generated and validated by elemental analysis [1]. ACCESS v1 was validated using *Synechococcus* sp. PCC 7002 grown in Media$A^+$ at 1% $CO_2$ and 300 $\mu E$ $m^{-2}$ $s^{-1}$. ACCESS v2 was validated using Synechococcus UTEX 2973 grown in BG11 at 1% $CO_2$ and 1000 $\mu E$ $m^{-2}$ $s^{-1}$. As a representative data set for this analysis we used the volumetric $CO_2$ uptake data points > 1 g/L/day from both experiments (**Supplemental Figure 4A**). The mean coefficient of variation (%CV) in the data set from ACCESS v1 were 12%, whereas the same data from ACCESS v2 was 6%, a 2-fold reduction in within-replicate variation across 4 days of volumetric $CO_2$ uptake rates. The volumetric $CO_2$ uptake rate depends on both the $CO_2$ levels and the flow rates. Since the $CO_2$-in values between these data sets were virtually identical (**Supplemental Figure 4B**) the only difference that could give rise to the increase in %CV of ACCESS v1 compared to ACCESS v2 were the flow rates. Indeed, analysis of either the mean coefficient of variation of the $CO_{2-(in)}$ mass transfer rates (**Supplemental Figure 4C**) or the flow rates between these two ACCESS builds revealed that ACCESS v1 had a nearly two-fold higher mean %CV’s compared to ACCESS v2 (**Supplemental Figure 4D**). This difference is visualized by the large error bars of the mean flow rates over the 4 days of bacterial growth that was used to validate these systems (**Supplemental Figures 4E,F**). Therefore we conclude that the reduction in the noise of ACCESS v2 compared to ACCESS v1 is due to the reduction in the variance of the flow rates between these two ACCESS builds.

Crucial to the creation of an ACCESS generated volumetric $CO_2$ uptake profile is the construction of a media baseline. This corrects for minute changes in $CO_{2(in)}$ over the long time course of a typical experiment (**Supplemental Figure 3**) as well as any absorption of inorganic carbon into the media. Moreover, the media baseline also determines the limit of detection for the instrument. Due to aforementioned problems with controlling the flow rates in ACCESS v1, the media baselines from ACCESS v1 were also noisy. If we define the limit of detection at 3 times the average standard deviation of the media baseline over the course of an entire experiment, and using the elemental analysis-validated data sets, this gives rise to a limit of detection of 435 mg $CO_2$/L/day from ACCESS v1 (**Supplemental Figure 5A**). In ACCESS v2 the limit of detection has been reduced by a factor of 3 to 142 mg $CO_2$/L/day (**Supplemental Figure 5B**). Lastly, ACCESS v2 employs the use of triplicate media blanks and quadruplicate cell cultures that increases the temporal sampling resolution 1.3-fold from 24 culture samples per day to 32 culture samples per day compared to ACCESS v1 which used duplicate media blanks and triplicate cell cultures [1]. Taken together, the quality of the data sets provided by ACCESS v2 has been significantly improved by more precise flow rate control and increasing the temporal sampling resolution.

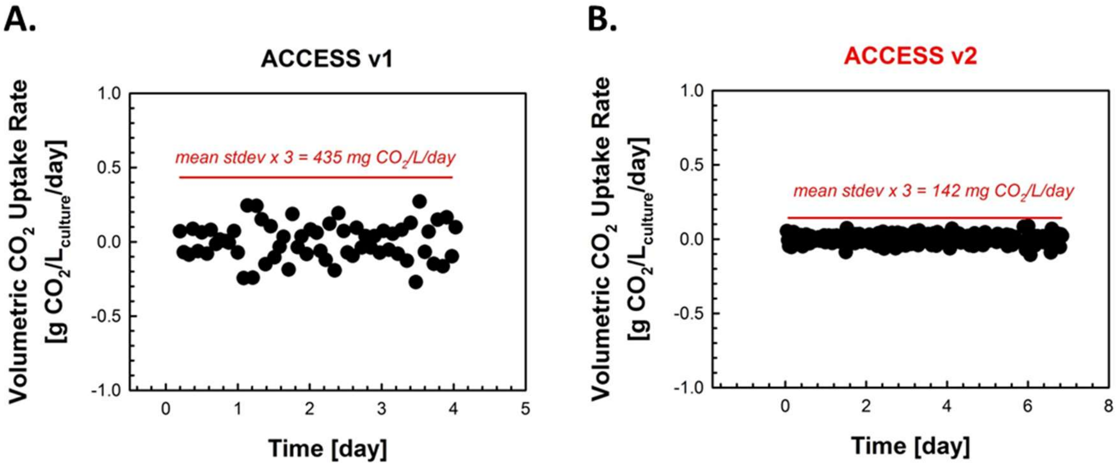


**Supplemental Figure 5. Comparison of the media baselines between ACCESS v1 and ACCESS v2.** The data used in this analysis corresponds to the elemental analysis-validated data sets for ACCESS v1 and ACCESS v2. **A.** The media$A^+$ baseline for the elemental analysis-validated data set for ACCESS v1. The red line corresponds to 3 times the average standard deviation of all media baseline data points. **B.** The BG11 baseline for the elemental analysis-validated data set for ACCESS v2. The red line corresponds to 3 times the average standard deviation of all media baseline data points.

### Multicultivator $OD_{720}$ correction and CFU correlation

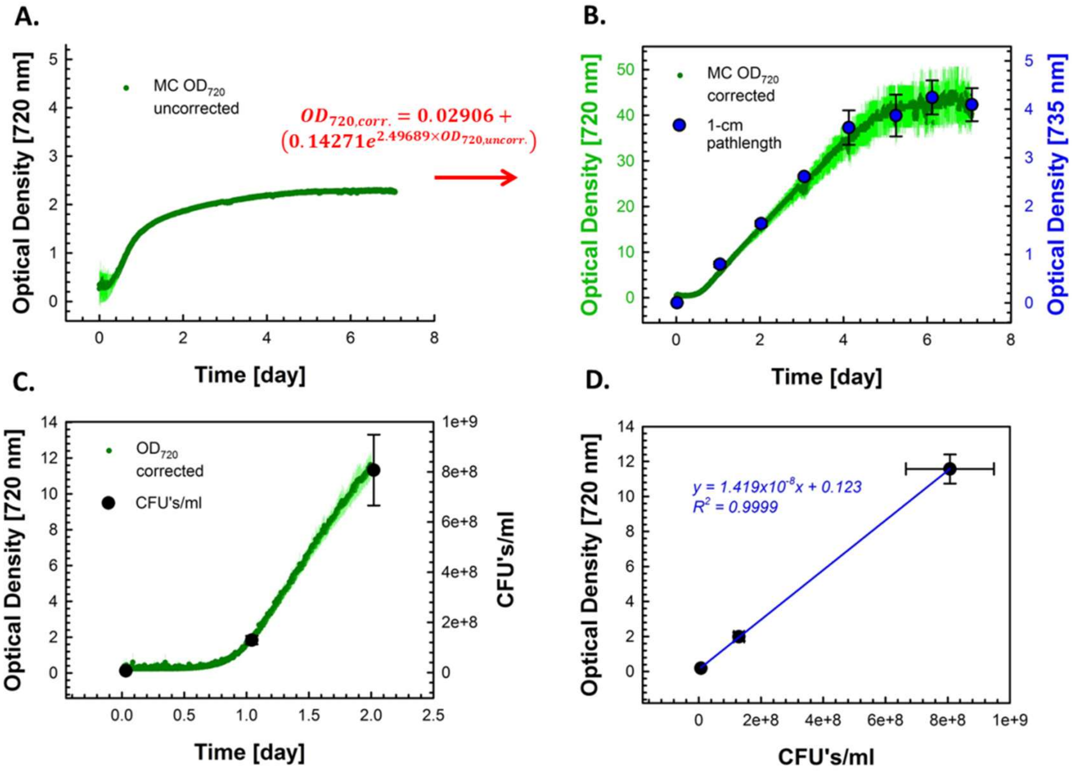


**Supplemental Figure 6. Multicultivator $OD_{720}$ correction and CFU correlations.** Wild-type 2973 was grown in 60 ml BG11 at 1% $CO_2$ bubbled at 1 vvm and 500 $\mu E\ m^{-2}\ s^{-1}$ in biological quadruplicate for this experiment. **A.** Raw $OD_{720}$ data directly from the multicultivator. Dark green represents the mean while light green represents the standard deviations. The $OD_{720}$ correction equation is shown in red. **B.** Corrected $OD_{720}$ values. Dark green represents the mean, light green represents the standard deviations. Superimposed in blue are 1-cm path length turbidity measurement determined at 735 nm using PolyPen handheld spectrophotometer. **C.** Corrected $OD_{720}$ correlation with colony forming units over the exponential phase. **D.** Linear correlation between corrected $OD_{720}$ values and CFU’s/ml. Linear regression equation is shown in blue. Error bars in all cases represent the standard deviations from the mean values of biological quadruplicates.

It was found that high resolution turbidity measurements from the multicultivator correlate strongly with either turbidity measurements taken at 735 nm from commonly used 1-cm path length cuvettes or from colony forming unit (CFU) counts when an optical density correcting equation, supplied by the manufacturer, was applied to turbidity data ($OD_{720}$, **Supplemental Figure 6**). All $OD_{720}$ measurements presented herein represent the corrected values.

#### $\mu_{diff}$ calculations

The high-resolution and accurate turbidity measurements provided by a Multicultivator presents a unique opportunity to calculate unbiased maximum specific growth rates of cyanobacterial strains. To achieve this we employed the specific growth rate equation from Monod [2] using a 3 hour sliding window to generate a differential specific growth rate over the entire course of the growth curve. We used the equation:

$$\mu_{diff} = \frac{log_2\left(\frac{y_2}{y_1}\right)}{(x_2 - x_1)}$$

Where $\mu_{diff}$ is the differential specific growth rate [$hr^{-1}$], the time quantity ($x_2 - x_1$) is set to 3 hrs, i.e. $x_2$= 3hrs + $x_1$, $y_2$ corresponds to the $OD_{720}$ value at time $x_2$, and $y_1$ corresponds to the $OD_{720}$ value at $x_1$. We used the base-2 logarithm because binary fission creates 2 cells from 1 cell, not 2.718 cells as would be implied from the use of the natural logarithm. We refer to this method as “unbiased” because it precludes the use of the experimenter’s judgement in ascertaining the linear portion of a growth curve when the turbidity measurements are plotted on a log scale, or arbitrarily fitting time points to an exponential function. Moreover, as cyanobacterial growth curves are most commonly generated from low resolution data sets where the sampling frequency is often 1/day, this method allows for a more accurate

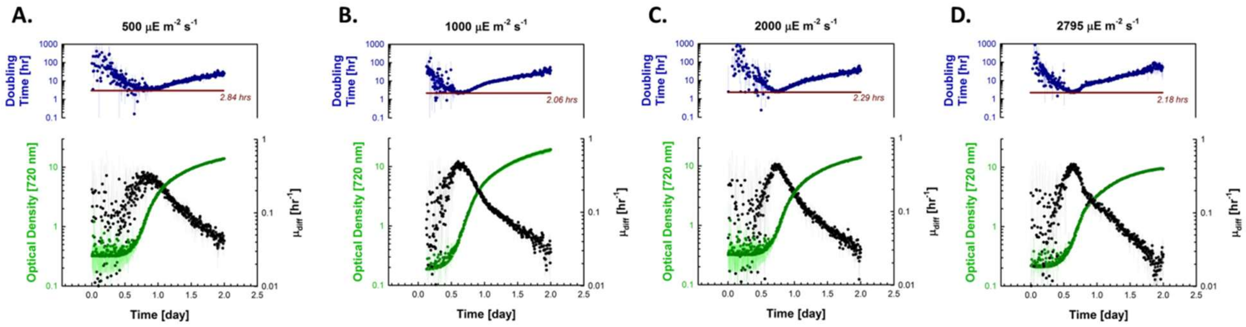


**Supplemental Figure 7. Unbiased maximum specific growth rate determination.** Wild-type 2973 was grown in 60 ml BG11+N at 1% $CO_2$ and the indicated light intensities in a Multicultivator. Green represents the high-resolution $OD_{720}$-corrected turbidity measurements. Black represents the differential specific growth ($\mu_{diff}$) calculated using a sliding window of 3 hrs. Doubling time was determined by taking the inverse of the $\mu_{diff}$. Red line represents the fasted generation time based on the maximum mean specific growth rate. Error bars represent standard deviations from the mean values of biological quadruplicates.

determination of the true exponential phase where the specific growth rate is both maximal and constant [2]. These data are visualized over the exponential phase using wild-type 2973 grown at 1% $CO_2$ under various light intensities in **Supplemental Figure 7**. To determine the fastest doubling time [hr] the inverse of the $\mu_{diff}$ is plotted above the figure ($\log_2(2)=1$). Consistent with the first descriptions from Monod, the specific growth rate accelerates in the beginning of the growth curve, reaches a maximum specific growth rate, also known as the steady-state, and then decelerates. Note that the duration of maximal specific growth rate (which corresponds to the fastest generation time) occurs for a relatively brief period of time with regards to the entire growth profile of wild-type 2973.

The maximum specific growth rates from each of replicates can be averaged and plotted as a function of light intensity. These data from wt2973 grown at 38 degrees at 1% CO2 and 3% CO2 are visualized in **Supplemental Figure 8**. It becomes clear from the figure that the maximum specific growth rate saturates at 1000 $\mu E\ m^{-2}\ s^{-1}$ and that the linear range of the maximum $\mu$-diff as a function of light intensity happens at lower light conditions, i.e. <1000 $\mu E\ m^{-2}\ s^{-1}$ .

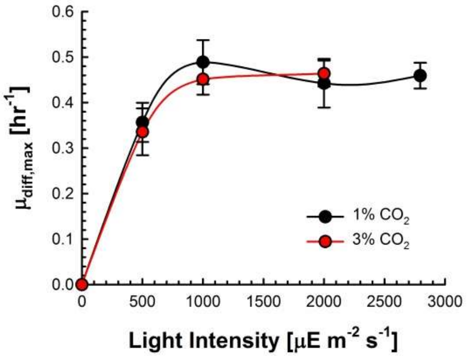


**Supplemental Figure 8. Maximum specific growth rates of wild-type 2973 as a function of light intensities grown at 1% $CO_2$ and 3% $CO_2$ at 38$^o$C.** Error bars represent the standard deviations from the mean values of biological quadruplicates.

#### Specific $CO_2$ Uptake Analysis of 2973_cscB+ induced to produce sucrose

The specific CO2 uptake profile of 2973_cscB+ induced to produce sucrose compared to the uninduced condition is shown in **Supplemental Figure 9A**. As was shown in the main text, the maximum specific CO2 uptake rate occurs early in the culture and corresponds to the maximum specific growth rate (**Figure 2B**). After this, the specific CO2 uptake rate decays monotonically and eventually reaches extremely low values of less than 30 mg $CO_2$ per liter of culture per day per $OD_{720}$ unit after day 4 (**Supplemental Figure 9A**).

2973_cscB+ was induced in the late exponential phase (**Supplemental Figure 9B,C**) and by 12 hours post-induction the specific $CO_2$ uptake rate did not decay as much as the uninduced control which therefore gives rise to a significantly higher specific $CO_2$ uptake rate (**Supplemental Figure 9C**). Interestingly, the volumetric $CO_2$ uptake rate from the induced cultures was no different in compared to the uninduced cultures over this same time frame, and eventually became significantly less than the uninduced cultures (**Supplemental Figure 9D**). However, the growth rate in the induced cultures starts slow down as soon as sucrose begins to be produced (**Supplemental Figure 9B**). Since the specific $CO_2$ uptake rate is a function of both the cell density and the volumetric $CO_2$ uptake rate, the decrease in $OD_{720}$ in the induced cultures relative to the uninduced cultures, while maintaining similar volumetric $CO_2$ uptake rates, gives rise to a

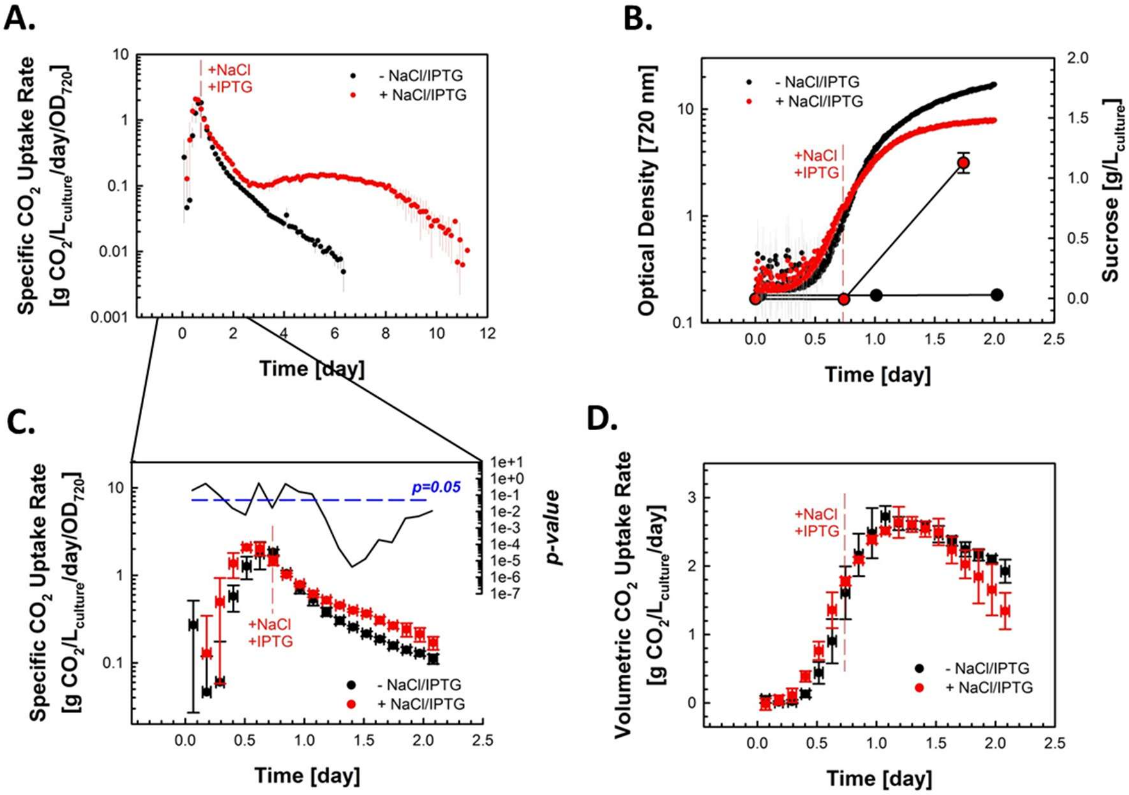


**Supplemental Figure 9. Specific uptake analysis of 2973_cscB+ induced to produce sucrose.** These data correspond to the experiment described in Figure 5. Black circles represent uninduced cultures (-NaCl/IPTG), red circles represent induced cultures (+NaCl/IPTG). The hashed line in each graph represents the time of induction. **A.** Specific CO2 uptake profile over the entire duration of the experiment. **B.** Optical density and sucrose production in the exponential phase. Sucrose levels are represented by filled circles. **C.** Specific CO2 uptake in the exponential phase. Superimposed are the p-values from a Student’s t-test at each time point comparing uninduced vs. induced (2-tailed, equal variance). **D.** The volumetric CO2 uptake rate in the exponential phase. All data points are “loop-averaged” rates (see above) where x-error bars represent the standard deviations from the time averaged rates within one sampling loop, n=4.

significantly higher specific CO2 uptake rate (**Supplemental Figure 9C**). The specific CO2 uptake rate in the induced cultures essentially remains flat in the growth-arrested sucrose producing state fixing approximately 100 mg $CO_2/L_{culture}/day/OD_{720}$ until decaying monotonically until cessation (**Supplemental Figure 9A**).

#### ACCESSing the optimal cell density for continuous cultivation in a turbidostat

It became clear after many ACCESS experiments that the point in the culture that corresponds to the maximum specific growth rate does not coincide with the point in the culture that corresponds to the maximum volumetric growth rate (**Figure 2**). Similarly, the cell density at which the maximum specific $CO_2$ uptake rate occurs is not the same as the cell density at which the maximum volumetric $CO_2$ uptake rate occurs (**Supplemental Figure 10**). For example, with wild-type 2973 grown at 1% $CO_2$ and 1000 $\mu E\ m^{-2}\ s^{-1}$ the difference between these two maximal rates is approximately 12 hours and corresponds to an order of magnitude fold-change in cell density. This observation has implications continuous phototrophic production schemes using a turbidostat where it is thought that the most productive point in the culture corresponds to the maximum specific growth rate [3]. However, this only holds true if biomass is the product. In the case of a secreted product, the point in the culture that corresponds to the maximum volumetric growth rate (or volumetric CO2 uptake rate) would be predicted to be the

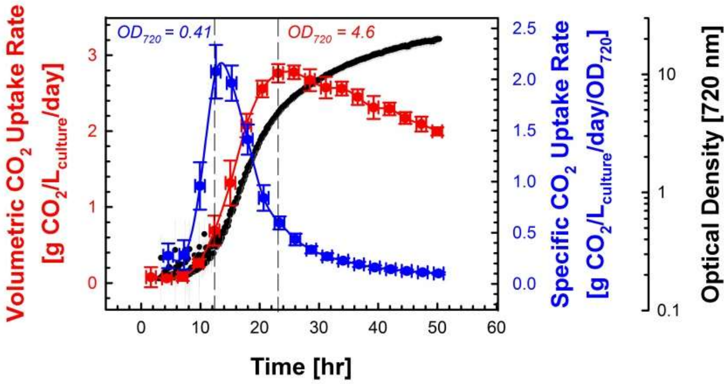


**Supplemental Figure 10. Maximum specific CO2 uptake rates occur at a different point in the culture than maxium volumetric CO2 uptake rates.** These data comes from wt 2973 grown at 1% CO2 and 1000 $\mu E\ m^{-2}\ s^{-1}$. Loop averaged volumetric CO2 uptake rates are shown in red. Loop averaged specific CO2 uptake rates ares shown in blue. Mean optical density is shown in black. Error bars represent the standard deviations from the mean values of biolgical quadruplicates.

optimal cell density set point. The intuitive reason for this is seen in **Supplement Figure 10**, where the volumetric CO2 uptake rate (which dictates the product secretion rate) that occurs at the maximum specific growth/CO2 uptake rate is approximately 4-fold lower than the maximum volumetric CO2 uptake rate of the culture. Therefore, titers that were achieved when setting the turbidostat at an optical density that corresponds to the maximum specific growth rate can theoretically be increased by setting the turbidostat to an optical density that corresponds to the maximum volumetric growth rate.

This may seem counter-intuitive because it means setting the optimum cell density to a level that corresponds to a specific growth rate that is much lower than the maximum specific growth rate (~3.5 fold lower in this data set, **Supplemental Figure 10**). However, a similar phenomenon was first reported by Myers and Graham in 1959 where the most productive period in continuous algal cultures occurs at a slightly higher density and at a lower specific growth rate [4]. Moreover, keeping the cell density at 1/2-1/4 $\mu_{max}$ has been described in the literature as a “rule of thumb” for maintaining the optimum cell densities in continuous microalgal cultures [5, 6]. ACCESS therefore provides a direct physiological explanation for this phenomenon by resolving the different cell densities for which maximal specific and volumetric CO2 uptake rates occur during batch culture.

| **Part** | **Description** | **Supplier** | **Catalogue Number** | **Unit Price*** | **Unit** | **Cost** | ***% Total Cost*** |
|---|---|---|---|---|---|---|---|
| **Aluminum tubing** | 6061 Aluminum Tubing, 3/8" OD Seamless Aluminum Round Tube, 0.04" Wall x 12" Length Metal Straight Pipe for Diy, Industry, Decoration, 4Pcs | Amazon | B0BWY6W9PL | $3/tube | 12 | $36.00 | *0.24%* |
| **Aluminum plate** | 6061 Aluminum Sheet, 8 x 8 x 1/8 Inches Thickness, Flat Plain Plate Panel Aluminum Sheet, Heavy Duty Metal Aluminum Sheet Plate 3mm | Amazon | B09V2D27KD | $12.92/plate | 1 | $12.92 | *0.08%* |
| **Culture tube off-gas connecting hose (silicon)** | 1/4 " ID Silicone Tubing, JoyTube Food Grade Silicone Tubing 1/4" ID x 3/8" OD 10 Feet High Temp Pure Silicone Hose Tube | Amazon | B07W5TGX8B | $1.00/ft | 10 ft | $10.00 | *0.07%* |
| **Y-shaped connector** | Quickun 3/8" Hose Barb Fitting Equal Barbed Y Shaped 3 Way Plastic Joint Splicer Mender Adapter Union for Air Line Tubing Pipe (Pack of 4) | Amazon | B08241VR92 | $1.75/unict | 2 | $3.50 | *0.02%* |
| **Condensation release valves** | Inline Shut Off Ball Valve 3/8 inch OD Tubing&Hose&Pipe Use Plastic Quick Connect Fittings for Water Purifier RODI System (Pack of 5) | Amazon | B01N1UZFML | $1.60/unit | 2 | $3.20 | *0.02%* |
| **Aluminum tubing connecting tubing** | DERNORD PVC Tubing 3/8"ID X 1/2"OD Flexible Clear Vinyl Hose 10 Feet for Food Grade | Amazon | B09LC2NWRM | $0.32/ft | 10 ft | $3.20 | *0.02%* |
| **hose clamps** | WINL Stainless Steel Hose Clamps 1/2'' - 24PK Size 4 Worm Gear Drive Hose Clamps Small Clamping Range 1/4 Inch to 5/8 Inch (6mm-16mm) for Automotive Fuel Line,1/4 Inch,1/2 Inch | Amazon | B08TW7FB5G | $0.43/clamp | 24 | $10.32 | *0.07%* |
| **solenoid-connecting reducer tubing** | Clear Vinyl PVC Tubing 1/4" ID X 3/8" OD Plastic Flexible Food Grade Hose 10 Feet | Amazon | B09TZR94JL | $1.10/ft | 10 ft | $11.00 | *0.07%* |
| **solenoid connecting tubing** | ATP - PVC18-14ANA Vinyl-Flex PVC Food Grade Plastic Tubing, Clear, 1/8" ID x 1/4" OD, 100 feet Length | Amazon | B00E6BCV0G | $0.15/ft | 100 ft | $15.00 | *0.10%* |
| **cold plate fastening bolts** | Mellewell 1/4-20 x 1-3/4" Hex Head Bolts with Hex Nuts and Thick Flat & Lock Washers, Fully Threaded, Stainless Steel 18-8, Plain Finish, 8 Sets | Amazon | B08695MMDT | $0.42/count | 8 | $3.36 | *0.02%* |
| **Gang valve** | 10-Way Air Flow Control Lever Valve with Airline Tubing Connector for Aquarium Fish Tank | Amazon | B08HCPFMJ6 | $16.99/count | 1 | $16.99 | *0.11%* |
| **Mini solenoids** | Aiyima 2PCS Two Position Three Way Miniature Solenoid Valve Small Electric Control Valve exhaust Drain valve DC 5V 6V | Amazon | B071Z8JQ7K | $12.49/count | 9 | $112.41 | *0.74%* |
| **indicator LEDs** | uxcell 10Pcs 10mm Pre Wired LED, Green DC3-6V Clear Lens, Light Emitting Diodes | Amazon | B07VG4C6CV | $0.93/count | 10 | $9.30 | *0.06%* |
| **circuit boards** | 6 Pcs Gold Plated Prototype PCB Boards for DIY Electronic Projects and Arduino Soldering Quality Universal Circuit Boards for Point-to-Point Soldering 3.5"x2.05"（Black） | Amazon | B0CT5T29YB | 14.99/count | 1 | $14.99 | *0.10%* |
| **diodes** | BOJACK 1N4007 Rectifier Diode 1 A 1000 V DO-41 Axial 4007 1 amp 1000 Volt Electronic Silicon Diodes (Pack of 125) | Amazon | B07Q6J9TNW | $5.99/pack | 1 | $5.99 | *0.04%* |
| **transistors** | 20pcs TIP120 TO-220 NPN Darlington Bipolar Power Transistor, 5A 60V HFE:1000, 3-Pin | Amazon | B07LG2C3MY | $0.40/count | 20 | $8.00 | *0.05%* |
| **1K Ohm resistors** | 1K Ohm Carbon Film Single Fixed Resistor 1/4 W (0.25 Watts) 5% Tolerance, (1K R, 1K ohm, 1K Ω) Resistor (40 Pack) | Amazon | B0BR6JNM1M | $0.10/count | 40 | $4.00 | *0.03%* |
| **22 Guge hook-up wires** | TUOFENG 22 AWG Wire Solid Core Hookup Wire, 6 Different Colored Breadboard Wires 30ft Each, Electronic Wire with PVC for Arduino | Amazon | B07TX6BX47 | $0.09/ft | 30 ft | $2.70 | *0.02%* |
| **Arduino MEGA** | MEGA 2560 R3 ATMEGA2560 + USB Cable + 30pcs 20cm Dupont Wires ATMEGA16U2 Compatible with Arduino IDE MEGA2560 R3 | Amazon | B0CRF4RN3Y | $19.98/count | 1 | $19.98 | *0.13%* |

| | | | | | | | |
|---|---|---|---|---|---|---|---|
| **Power supply** | 9VDC 1A Arduino Compatible Power Supply Adapter 110V AC 5.5 x 2.1mm Tip Positive Part#LJH -186 | Amazon | B018OLREG4 | $7.49/count | 1 | $7.49 | *0.05%* |
| **rocker switch** | DaierTek ON Off Round Rocker Switches SPST 20mm Mini 12 Volt DC Mini Circle Toggle Switch 12V for Car Automotive RV 2 Pin Switch 120V Wired KCD1-5Pack | Amazon | B07S1MV462 | $1.28/count | 5 | $6.40 | *0.04%* |
| **D6F-P Flow Sensor** | Omron D6F-P0010A1 flow sensor | Mouser | 653-D6F-P0010A1 | $57.75/count | 1 | $57.75 | *0.38%* |
| **GMP252 CO2 Probe** | GMP252 CO2 Probe | Vaisala | GMP25261C0B8H3 | $1035/count | 1 | $1,035.00 | *6.81%* |
| **Indigo 80** | Vaisala CO2 Indicator | Vaisala | INDIGO80D1A1N1N0 | $1694/count | 1 | $1,694.00 | *11.14%* |
| **Gas flow through adapter** | Adaptor which screws on to the GMP252 to allow for gas flow readings (as opposed to environmental readings) | Vaisala | ASM212011SP | $99/count | 1 | $99.00 | *0.65%* |
| **Multicultivator** | MC1000-OD-CW-60, ID#PSI27144, Photon Systems Instruments, Czech Republic | PSI | MC 1000-OD | ~$7000/count | 1 | $7,000.00 | *46.05%* |
| **Water bath** | Fisher Sci Isotemp 3016 | Fisher Sci | 13-874-180 | ~$5000/count | 1 | $5,000.00 | *32.89%* |
| | | | | | **sum** | **$15,202.50** | |

**Table 1. Parts list for ACCESS v2. Prices as of 12/12/2025.**

#### *.stl files:

aluminum plate condensor water side 02.stl

Autosampler Box 01 lid02.stl

condenser plate for aluminum tubes.stl

Autosampler Box 01.stl

Flow meter box lid.stl

Flow meter box.stl

power switch holder.stl
